# A Cross-Tissue Multi-Omics Atlas of Brain Transcriptomes and Liquid Biopsy EV Proteomes in Parkinson’s Disease and Multiple System Atrophy

**DOI:** 10.64898/2026.11.24.768920

**Authors:** Emma Hyoeun Lee, Youngjin Lee, Kyeong Beom Jo, Hyunmi Song, Jisu Han, Jong Hyun Seo, Gunwoo Park, Maria Seo-Hyun Kim, Hwanseok Shim, Eunkyung Lee, Chaeyeon Song, Ji-Hwan Park, Jung-Hyun Choi, Hunsang Lee, Joon-Yong An, Ki-Jun Yoon, Han-Joon Kim, Ji-sun Kim, Ji-Eun Kim, Dae-Kyum Kim

## Abstract

Parkinson’s disease (PD) and Multiple System Atrophy (MSA) are progressive synucleinopathies characterized by widespread molecular alterations across neuronal and glial populations. While brain tissue provides direct insight into disease mechanisms, liquid biopsies, particularly extracellular vesicles (EVs) in plasma, cerebrospinal fluid (CSF), and urine, offer a minimally invasive avenue for clinical diagnosis and monitoring. However, the extent to which cell-type-specific brain transcriptional changes translate into detectable circulating protein signatures remains unclear. Here, we present a comprehensive multi-omics meta-analysis integrating eight human post-mortem brain single-nucleus RNA-sequencing (snRNA-seq) datasets with eight circulating proteomic datasets. We uniformly reprocessed and analyzed over 1 million nuclei, spanning ∼20,000 protein-coding genes across four broadly defined disease-relevant brain regions from 171 individuals alongside ∼8,000 liquid biopsy proteins from over 400 individuals. We resolved cell-type-specific differentially expressed genes (DEGs) across dopaminergic neurons, microglia, astrocytes, and oligodendrocytes alongside disease-specific differentially expressed proteins (DEPs) in peripheral biofluids. Mapping brain DEGs onto liquid biopsy proteomes revealed that ∼25% of brain DEGs were detectable as biofluid DEPs in at least one dataset, while multi-cohort filtering prioritized 32 unique recurrent cross-omic biomarkers. These include concordantly regulated markers of complement and glial reactivity (C1QB, C3, CHI3L1), neurotrophic and neuropeptide signaling (IGFBP5, NRP1, SST), lipid metabolism (LPL, APOC1), proteostasis (HSP90B1), and cytoskeletal/extracellular matrix remodeling (MMP2, PLOD1), alongside inversely regulated chaperones and synaptic/vascular factors (HSP90AA1, CAMK2A, VWF). Furthermore, cross-omic protein-protein interaction networks converged on pathways governing chaperone-mediated protein folding, ubiquitin-proteasome degradation, mitochondrial bioenergetics, and SNARE-mediated vesicular transport. Ultimately, this integrative atlas links brain cell-type-specific transcriptomic dysregulation to accessible EV cargo, providing a scalable framework for mechanistically informed liquid biopsies in neurodegeneration.

## Introduction

Neurodegenerative diseases (NDDs) emerge as a public-health challenge driven by aging populations and the absence of approved disease-modifying therapies (GBD 2021 Nervous System Disorders Collaborators 2024; Su et al. 2025; Gonzalez-Robles et al. 2025). Among them, Parkinson’s disease (PD) and multiple system atrophy (MSA) are progressive alpha-synucleinopathies driven by heterogeneous pathological processes, including α-synuclein aggregation, neuroinflammation, synaptic dysfunction, and widespread cellular loss (Coukos and Krainc 2024; Krismer et al. 2024; Ndayisaba et al. 2025). PD, the second most common NDD, is characterized by the selective degeneration of dopaminergic (DA) neurons accompanied by molecular perturbations across neuronal, glial, and vascular compartments (Morris et al. 2024; Aman 2022; Coukos and Krainc 2024). By contrast, MSA progresses more rapidly and is defined primarily by oligodendroglial cytoplasmic inclusions. Despite these distinctions, overlapping motor and prodromal features frequently complicate its clinical differentiation from PD at early stages when intervention would be most impactful (Tolosa et al. 2026; Hansson 2021; Krismer et al. 2024; Wilkens and Hopfner 2026). Because the human brain remains largely inaccessible in living patients, directly monitoring these dynamic molecular changes is extraordinarily difficult, creating an urgent need for minimally invasive liquid biopsy biomarkers that capture central nervous system (CNS) pathology in real time (Hansson 2021; Valletta et al. 2025; Alcolea et al. 2023; Irmady et al. 2023).

Liquid biopsies, such as extracellular vesicles (EVs) circulating in plasma, cerebrospinal fluid (CSF), and urine, offer a promising avenue for bridging this translational gap (Lizarraga-Valderrama and Sheridan 2021; Budnik et al. 2016; J. Chen et al. 2025). EVs are capable of carrying labile proteins, RNAs, and lipids across the blood-brain barrier (BBB), shielding them from enzymatic degradation while preserving multiprotein complexes and cell-type-specific molecular signatures from parent neurons, glia, and vascular cells (Budnik et al. 2016; Park et al. 2024). In synucleinopathies, they play a dual role, promoting disease progression by facilitating the intercellular propagation of misfolded α-synuclein oligomers and inflammatory mediators, but also offering therapeutic potential by modulating various neurodegeneration processes, such as neuroinflammation and neuronal survival (Sarkar and Patranabis 2024; Lizarraga-Valderrama and Sheridan 2021; Ndayisaba et al. 2025; Xie et al. 2022). Consequently, recent proteomic profiling of plasma, CSF, and biofluid-derived EVs, including efforts from our group, has uncovered marked immune, synaptic, and proteostatic alterations in PD and MSA (J.-S. Kim et al. 2026; Y.-T. Zhang et al. 2025; Vacchi et al. 2020; Chan et al. 2023; Hong et al. 2024).

Despite these advances in peripheral profiling, establishing how circulating protein alterations relate to cell-type-specific pathological changes in the brain remains a major challenge (Hansson 2021; Valletta et al. 2025; Alcolea et al. 2023; Irmady et al. 2023). In the diseased brain, single-nucleus RNA-sequencing (snRNA-seq) studies have resolved profound, lineage-specific transcriptional remodeling across vulnerable CNS populations, including bioenergetic and synaptic failure in DA neurons, reactive neuroinflammation in microglia and astrocytes, and impaired myelination alongside proteotoxic stress in oligodendrocytes (Kamath et al. 2022; Fiorini et al. 2024; Zhu et al. 2024; Nido et al. 2025). However, peripheral fluid and EV biomarker studies rarely validate whether candidate proteins detected in biofluids directly correspond to these cell-type-specific transcriptional alterations in post-mortem brain tissue (Hällqvist et al. 2024; Zhu et al. 2024; Nido et al. 2025). Without systematic cross-tissue integration linking the originating brain tissue to circulating proteomes, it remains uncertain whether liquid biopsy biomarkers genuinely reflect central cell-type-specific pathology or secondary systemic confounds.

To address this gap, we performed a comprehensive multi-omics meta-analysis integrating >1.06 million human post-mortem brain snRNA-seq profiles (∼20,000 protein-coding genes across 217 samples from eight cohorts) spanning four vulnerable brain regions with eight liquid biopsy proteomics datasets (∼8,000 post-QC proteins across 617 samples) encompassing plasma, plasma EVs, CSF, CSF EVs, and urinary EVs in PD and MSA (**Figure 1A**). By resolving cell-type-specific differentially expressed genes (DEGs) across DA neurons, microglia, astrocytes, and oligodendrocytes and mapping them onto EV-enriched circulating differentially expressed proteins (DEPs), we systematically evaluated the peripheral detectability of central pathology. Through stringent multi-cohort recurrence filtering, we prioritized 32 reproducible cross-omic biomarkers, distinguishing concordantly regulated mediators of complement activation, glial reactivity, lipid metabolism, and extracellular matrix (ECM) remodeling from inversely regulated chaperones and synaptic or vascular factors. After excluding previously age-associated proteins, protein-protein interaction networks converged on proteostasis, mitochondrial dysfunction, and vesicular trafficking. Ultimately, this integrative atlas links cell-type-specific brain transcriptomic dysregulation to accessible EV cargo, establishing a biologically informed framework for liquid biopsies in PD and MSA.

**Figure 1.**
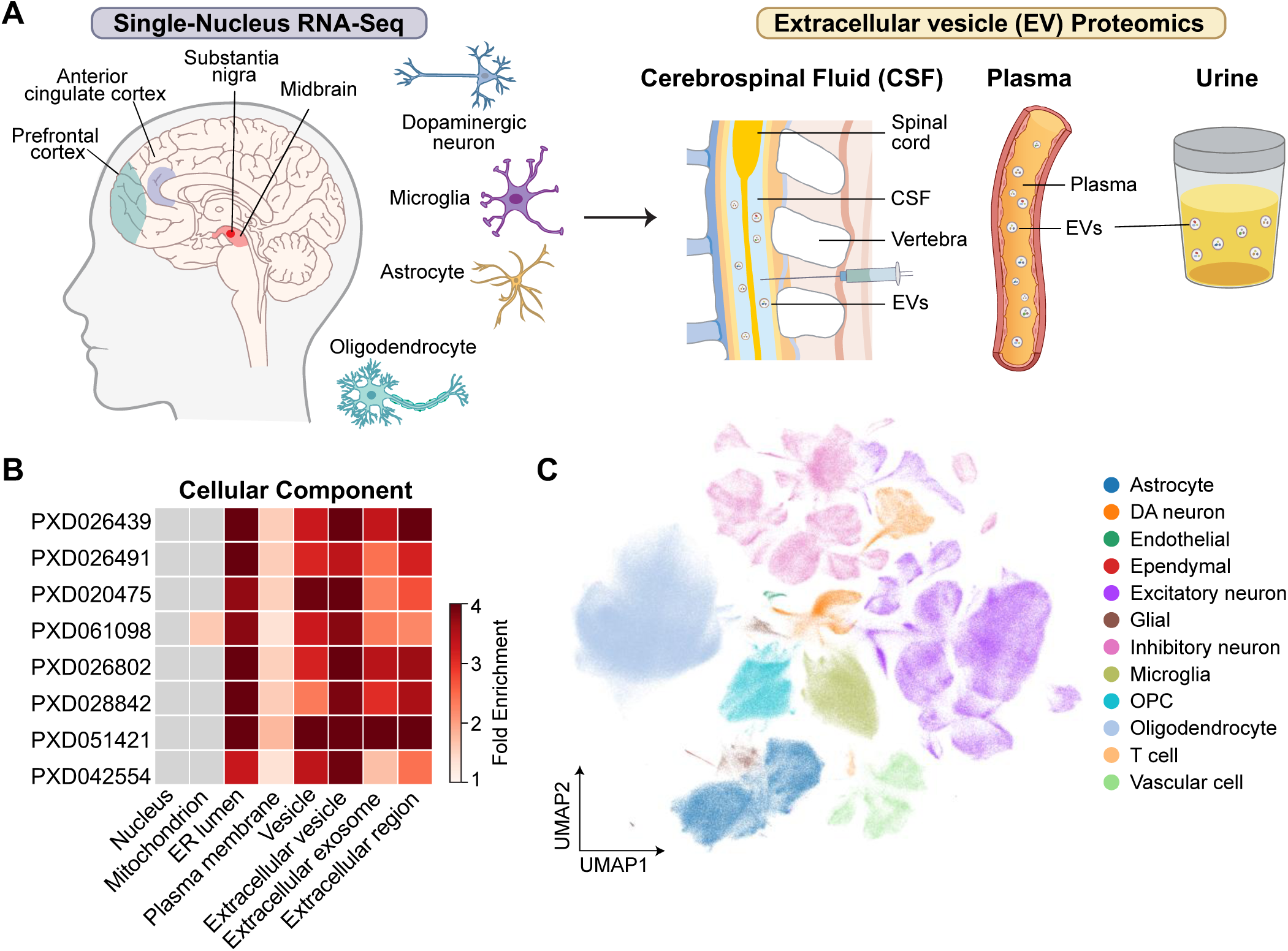
Integrative multi-omics profiling of brain single-nucleus RNA-sequencing (snRNA-seq) and liquid biopsy EV proteomics in PD and MSA. (A) Schematic overview of multi-omics cohort collection and cross-tissue integration. Post-mortem human brain regions associated with α-synuclein pathology, including the prefrontal cortex, anterior cingulate cortex, substantia nigra, and midbrain, were profiled by snRNA-seq to resolve cell-type-specific transcriptional alterations across major CNS populations, including DA neurons, microglia, astrocytes, and oligodendrocytes. Peripheral biofluids, including plasma, CSF, and urine, were analyzed via EV proteomics to capture circulating EV-associated protein signatures. (B) Heatmap of GO Cellular Component enrichment analysis across eight liquid biopsy proteomics datasets obtained from the ProteomeXchange Consortium. Color intensity indicates fold enrichment for EV-associated terms, including extracellular exosome, extracellular vesicle, extracellular region, vesicle, plasma membrane, and ER lumen, and EV-negative control terms of nucleus and mitochondria, demonstrating consistent enrichment of vesicular cargo across all cohorts. (C) UMAP embedding of integrated post-mortem brain snRNA-seq profiles across HC, PD, and MSA cohorts following scVI batch correction and Leiden clustering. Each nucleus was colored by 12 annotated cell-type clusters: Astrocyte; Glial cell; DA neuron; Endothelial; Vascular cell; Excitatory neuron; Inhibitory neuron; Microglia; OPC (oligodendrocyte precursor cell); Oligodendrocyte; T cell; and Ependymal.

## Methods

Detailed methods are in the **Supplementary Material**. A summarized method is included below instead.

### Liquid biopsy proteomics quantification and enrichment analysis

Eight liquid biopsy proteomics datasets spanning plasma, plasma EVs, CSF, CSF EVs, and urinary EVs across 617 samples from 437 individuals (171 healthy controls (HC), 204 PD, and 62 MSA) were retrieved from the ProteomeXchange Consortium (Deutsch et al. 2023) (**Supplementary Table 1**). Raw data-dependent acquisition (DDA) and data-independent acquisition (DIA) mass spectrometry files were quantified against the UniProt human reference proteome (March 2026; 5% False discovery rate (FDR)) using MaxQuant (v2.6.8.0) (Cox and Mann 2008) and DIA-NN (v2.3.2) (Demichev et al. 2020), respectively, detecting 7,955 unique post-QC proteins. Following data acquisition, data-type-specific normalization and log_2_ transformation were performed, and differential protein abundance was evaluated for each dataset. Gene Ontology (GO) Cellular Component enrichment analysis was performed using DAVID (D. W. Huang et al. 2009) across all detected proteins per dataset (using the top 2,000 most abundant proteins for PXD061098 to match proteome coverage depth).

### Brain snRNA-seq processing and differential expression analysis

Eight post-mortem human brain snRNA-seq datasets comprising 217 samples from 171 individuals (72 HC, 93 PD, and 6 MSA) across four vulnerable brain regions were obtained from Gene Expression Omnibus (GEO) and European Genome-phenome Archive (EGA) (**Supplementary Table 2**). Quality control was applied uniformly in R using Seurat (v5) (Hao et al. 2024) and scDblFinder (v1.24.10) (Germain et al. 2021) based on Ensembl annotations (v108, GRCh38), retaining 1,060,802 high-quality nuclei and 39,839 genes. Datasets were merged and processed in Python using Scanpy (v1.12) (Wolf et al. 2018), with batch effects and sample-level covariates corrected via deep generative modeling in scVI (v1.4.2) (Lopez et al. 2018; Gayoso et al. 2022). Leiden clustering (Traag et al. 2019) and UMAP visualization (McInnes et al. 2018), followed by automated annotation with CellTypist (v1.6.3) (Domínguez Conde et al. 2022) and manual marker curation, resolved 12 cell-type clusters. Pseudobulk count matrices were generated per cell type and sample using decoupleR (v2.1.6) (Badia-I-Mompel et al. 2022) and analyzed for differential gene expression using PyDESeq2 (v.0.5.4) (Muzellec et al. 2023).

### Cross-omics biomarker prioritization

Transcriptomic Ensembl IDs and proteomic UniProt accessions were standardized to official HGNC gene symbols. DEGs across four major CNS cell types [DA neurons, microglia, astrocytes, and oligodendrocytes] and DEPs were defined using uniform thresholds of |log_2_Fold change (FC)|>0.5 and *p*<0.05 (with |log_2_FC|>1.0 and *p*<0.05 applied to NR4A2-enriched neuronal populations in sn03) (Kamath et al. 2022). Reproducible cross-omics candidates were prioritized by intersecting recurrent DEGs and DEPs altered in a consistent intra-modality direction across at least two independent cohorts (n ≥ 2; retaining all significant MSA brain DEGs from the single available MSA snRNA-seq dataset sn08) and categorizing candidates into directionally concordant or inversely regulated brain–biofluid markers.

### Protein-protein interaction (PPI) network analysis

To delineate shared functional pathways, overlapping markers altered in ≥ 1 brain snRNA-seq dataset and ≥ 1 liquid biopsy proteomics dataset were pooled across cell types within each disease, excluding age-dependent proteins (J.-S. Kim et al. 2026). Disease-specific PPI networks were constructed using the STRING database (Szklarczyk et al. 2025) via stringApp (v2.2.0) (Doncheva et al. 2019) in Cytoscape (v3.10.4) (Shannon et al. 2003) at a minimum confidence score of 0.7, and enriched functional modules were identified using Spatial Analysis of Functional Enrichment (SAFE; v1.0.0.beta7) (Baryshnikova 2016).

## Results

### Liquid Biopsy proteomes are consistently enriched for EV cargo and capture widespread protein alterations in PD and MSA

To characterize circulating proteomic changes in PD and MSA, we analyzed eight ProteomeXchange datasets (Deutsch et al. 2023) spanning plasma, plasma EVs, CSF, CSF EVs, and urinary EVs (**Figure 1A; Supplementary Table 1; pd01-04, msa01, pdmsa01-03**). Across 617 samples from 437 individuals for healthy controls (HC; n = 171), PD (n = 204), and MSA (n = 62), we detected 7,955 unique post-QC proteins with substantial overlap between PD and MSA.

To confirm the enrichment of vesicular cargo across these biofluids, GO Cellular Component enrichment analysis was performed across all eight datasets, revealing consistent enrichment of EV-related terms (**Figure 1B**). Notably, EV-related terms such as “extracellular vesicle,” “extracellular exosome,” “extracellular region,” “vesicle,” “plasma membrane,” and “endoplasmic reticulum (ER) lumen” were significantly enriched, whereas intracellular nuclear and mitochondrial terms showed minimal, non-significant enrichment (**Figure 1B**). Furthermore, canonical EV markers established by Minimal Information for Studies of Extracellular Vesicles (MISEV) guidelines, including tetraspanins (CD9, CD63, CD81), ESCRT accessory proteins (PDCD6IP/ALIX, TSG101, SDCBP/Syntenin-1), and membrane-associated proteins (FLOT1, ANXA2, ANXA5) (Théry et al. 2018; Welsh et al. 2024), were consistently detected, validating the strong representation of vesicular cargo across all eight studies.

Differential expression analysis (|log_2_FC|>0.5, *p*<0.05) identified 4,472 unique DEPs in PD and 491 unique DEPs in MSA. Across both disorders, we detected 4,586 unique DEPs, comprising 2,332 upregulated and 2,562 downregulated protein alterations (including 308 proteins with cohort- or biofluid-dependent directional differences).

### Integrated brain snRNA-seq reveals lineage-specific bioenergetic, neuroinflammatory, and proteotoxic transcriptional remodeling in PD and MSA

To characterize brain transcriptomic alterations in PD and MSA, we analyzed eight publicly available snRNA-seq datasets (**Supplementary Table 2; sn01-sn08**) comprising 217 post-mortem samples from 171 individuals (HC, PD, and MSA) across four vulnerable brain regions: substantia nigra, midbrain, prefrontal cortex, and anterior cingulate cortex (**Figure 1A; Supplementary Table 2**). Integration following scVI batch correction and Leiden clustering resolved 12 cell-type clusters and captured nearly 20,000 unique protein-coding genes across >1 million quality-controlled nuclei (**Figure 1C**). We then characterized pseudobulk differential gene expression across DA neurons, microglia, astrocytes, and oligodendrocytes, as described below.

#### i) DA Neurons

Across PD snRNA-seq datasets, DA neuron-specific DEGs reflected impaired mitochondrial bioenergetics and synaptic function. Mitochondrial oxidative phosphorylation and quality-control genes were predominantly downregulated compared to healthy controls, including PINK1, NDUFA1, NDUFA2, and NDUFA12, alongside complex I assembly factors NDUFAF3, NDUFAF4, and NDUFAF8 (Matsuda et al. 2013). Genes governing dopamine synthesis and reuptake, including TH and SLC6A3, were also downregulated (Huot and Parent 2007; Reith et al. 2022), whereas stress-inducible chaperones HSPA1A and HSPA1B were upregulated (Wu et al. 2021). Together, these findings indicate reduced bioenergetic and neurotransmitter programs accompanied by heightened proteotoxic stress in PD DA neurons. Because the single MSA snRNA-seq dataset profiled the prefrontal cortex, DA neurons were not captured and were excluded from MSA analysis.

#### ii) Microglia

Microglia exhibited alterations in inflammatory signaling and innate immune regulation in PD and MSA. NFKB1 was upregulated in both diseases, whereas IRF1 exhibited divergent expression patterns, being upregulated in PD but downregulated in MSA. In PD, genes driving activated pro-inflammatory microglial states (SPP1, RUNX1) were upregulated, whereas the chemokine CCL2 was downregulated (De Schepper et al. 2023; M. Huang et al. 2025; Errede et al. 2022). Phagocytic and innate immune regulators were similarly perturbed, with TREM2 upregulated and complement receptor subunit ITGAM downregulated (Feiten et al. 2026; Wilton et al. 2023), indicating dysregulated microglial inflammatory and phagocytic programs.

#### iii) Astrocytes

Disrupted glutamate clearance and metabolic homeostasis characterized astrocytic transcriptional changes in PD and MSA. Glutamate and bicarbonate transporters (SLC1A2, SLC1A3, SLC4A4) and glutamine synthetase (GLUL) were consistently downregulated across PD datasets (Cooper and Jeitner 2016), alongside gap-junction connexins GJB6 and GJA1 (Lutz et al. 2009). Conversely, antioxidative metallothioneins, most notably MT2A (three PD datasets) and MT3, were upregulated (Ling et al. 2016; Koh and Lee 2020). Astrocyte reactivity markers CD44 and S100B (shared across PD and MSA) were upregulated, whereas the perivascular water channel AQP4 was downregulated (Bradford et al. 2024; Xiao and Hu 2014), reflecting impaired homeostatic coupling and heightened reactive gliosis.

#### iv) Oligodendrocytes

Oligodendrocytes displayed suppressed myelination programs coupled with elevated stress responses. Myelin structural genes MBP, MOG, and MOBP were downregulated in PD, while MOBP and PLP1 were downregulated in MSA (Galiano et al. 2006; Scolding et al. 1989; Kaushansky et al. 2010; D. Kim et al. 2021), accompanied by reduced expression of the lineage transcription factor OLIG2 in PD (K. Zhang et al. 2022). Conversely, protein-folding chaperones CRYAB, HSP90AB1, HSPA1A (six PD datasets), and HSPA1B (four PD datasets) were reproducibly upregulated across PD and MSA (Isik et al. 2026; Wu et al. 2021), demonstrating compromised myelin maintenance alongside chronic proteotoxic stress.

### Cross-omics integration of brain transcriptomes and liquid biopsy proteomes prioritizes 32 recurrent concordant and inversely regulated biomarkers

We next assessed the extent to which cell-type-specific brain DEGs were represented in the liquid biopsy proteomes (**Figure 2A**). Across four brain cell types, approximately 23-27% of cell-type-specific DEGs overlapped with significant DEPs in at least one liquid biopsy dataset, with microglial DEGs showing the highest representation and oligodendrocyte DEGs the lowest.

**Figure 2.**
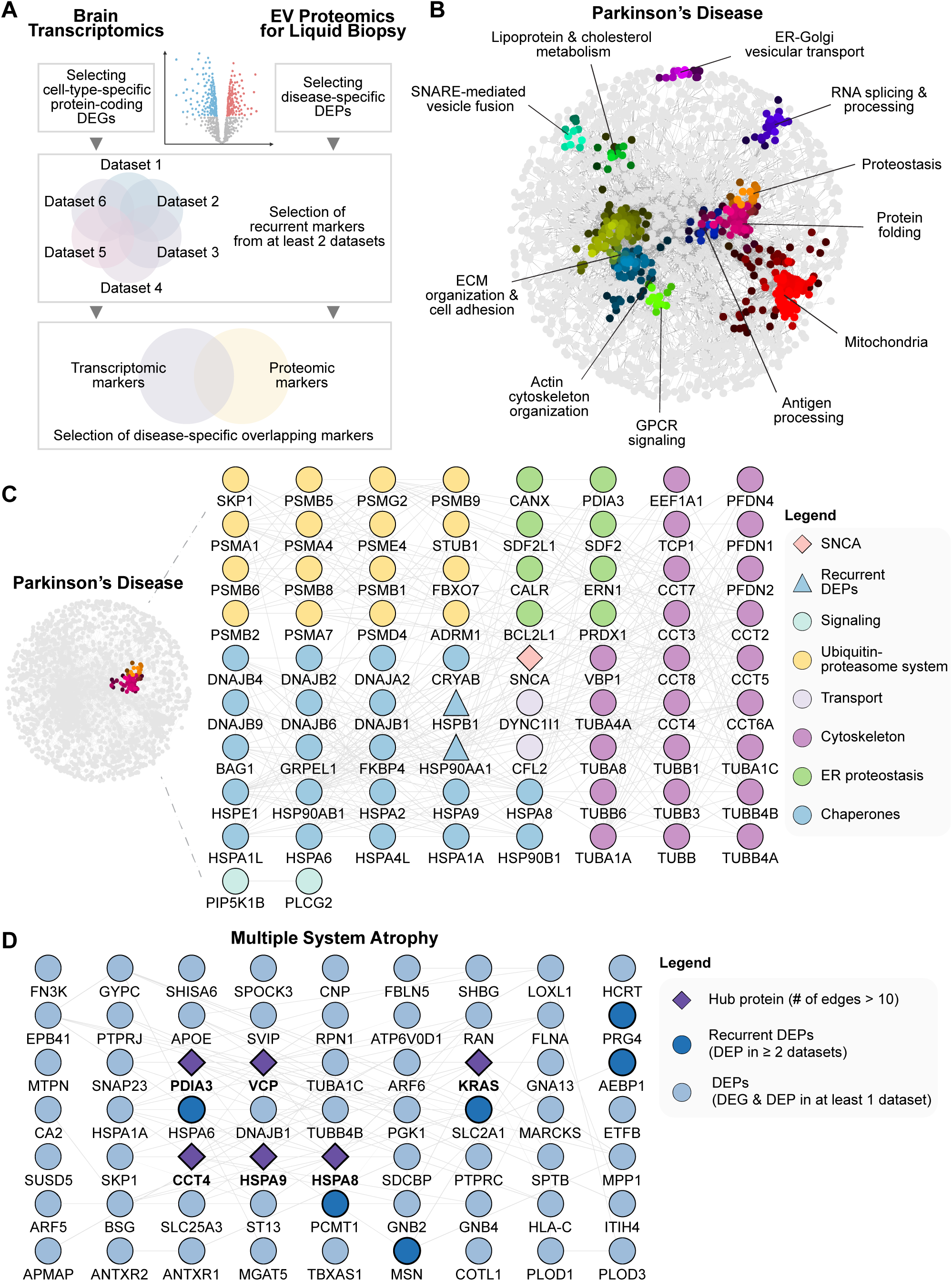
Cross-omics biomarker prioritization workflow and protein–protein interaction (PPI) network analysis of shared brain–liquid biopsy molecular alterations in PD and MSA. **(A)** Analytic workflow for identifying disease- and cell-type-specific overlapping biomarkers between the brain transcriptome and circulating EV proteome. Cell-type-specific protein-coding DEGs from brain snRNA-seq datasets and disease-specific DEPs from liquid biopsy proteomics datasets were identified using thresholds of |log_2_FC|>0.5 and *p*<0.05 (with a stricter threshold of |log_2_FC|>1 and *p*<0.05 applied to NR4A2-enriched neuronal populations in sn03). Recurrent transcriptomic and proteomic markers reproducibly detected in at least two independent datasets (n≥2; except for MSA brain DEGs, which were retained from a single available snRNA-seq dataset) were intersected to prioritize robust cross-omics biomarker candidates. **(B)** STRING PPI network (interaction confidence score≥0.7) of shared molecular alterations in PD, constructed from genes/proteins differentially expressed in at least one brain snRNA-seq dataset and at least one liquid biopsy proteomics dataset. Dashed outlines denote functional modules identified by SAFE based on GO annotations, capturing pathways involved in proteostasis, protein folding, mitochondria, ER–Golgi vesicular transport, SNARE-mediated vesicle fusion, lipoprotein and cholesterol metabolism, RNA splicing and processing, ECM organization and cell adhesion, actin cytoskeleton organization, GPCR signaling, and antigen processing. **(C)** High-resolution 74-node subnetwork extracted from the proteostasis and protein-folding clusters of the PD PPI network in (B). The subnetwork encompasses four major functional groups: (i) heat-shock chaperones and co-chaperones; (ii) TRiC/CCT chaperonins, prefoldins, and cytoskeletal tubulins; (iii) ubiquitin–proteasome system components and regulators; and (iv) ER protein quality-control and cellular stress-response proteins. Additional peripheral nodes are involved in phosphoinositide signaling and cytoskeletal regulation. **(D)** STRING PPI network of shared brain–liquid biopsy molecular alterations in MSA, illustrating interactions among overlapping markers identified as both brain DEGs and liquid biopsy DEPs in at least one dataset. The light-shaded nodes represent DEPs identified as both a DEG and a DEP in at least one dataset, dark-shaded nodes represent recurrent DEPs identified as a DEG in a single MSA dataset and a DEP in at least two datasets (n≥2), and diamond-shaped nodes indicate network hub proteins with more than 10 interaction edges (>10 edges).

To prioritize reproducible cross-omic signals, recurrent DEGs and DEPs were defined as those significantly altered in at least two datasets of each modality, while retaining all significant MSA brain DEGs from the single available MSA snRNA-seq dataset for integration with recurrent MSA DEPs. Altogether, this yielded over 4,000 unique recurrent brain DEGs and nearly 200 unique recurrent liquid biopsy DEPs. Intersecting recurrent DEG and DEP sets by disease, cell type, and intra-modality direction identified 46 recurrent overlaps (38 in PD and 8 in MSA), corresponding to 32 unique cross-omic candidate genes across PD (26 genes) and MSA (7 genes), with PRG4 shared between both disorders (**Supplementary Table 3**).

Of these, 20 unique genes (26 overlaps) showed directionally concordant alterations between brain and biofluids, spanning five major pathophysiological themes (**Supplementary Table 3**):

#### i) Neuroinflammation and Immune Regulation

In PD, complement components C1QB (microglia, oligodendrocytes), C3 (oligodendrocytes), and C5 (microglia) were concordantly upregulated in brain and biofluids, together with lysosomal deoxyribonuclease DNASE2 (oligodendrocytes), implicating complement-associated alterations and lysosomal DNA processing (Stevens et al. 2007; Li et al. 2025; Tansey and Goldberg 2010). In MSA, CHI3L1 (YKL-40), a neuroinflammatory marker, was concordantly elevated in microglia and biofluids (Jiang et al. 2023).

#### ii) Proteostasis and Protein Repair

In PD, the ER chaperone HSP90B1 (GRP94) and Golgi N-glycosylation enzyme MGAT1 were concordantly upregulated in astrocytes and microglia, respectively, and in biofluid proteomes, suggesting alterations in protein maturation and quality control (Marzec et al. 2012; He et al. 2024; Höhn et al. 2020). In MSA, protein-repair methyltransferase PCMT1 was concordantly downregulated in microglia and biofluids (DeVry and Clarke 1999).

#### iii) Neuronal Signaling and Development

In PD, IGF-binding protein IGFBP5 (astrocytes and DA neurons) and axon-guidance co-receptor NRP1 (DA neurons) were concordantly upregulated in brain and biofluids (Guo et al. 2024; Gu et al. 2003). Conversely, somatostatin (SST), a major neuromodulator, was concordantly downregulated in PD astrocytes and microglia and corresponding biofluid proteomes (Song et al. 2021).

#### iv) Lipid Metabolism

In PD, lipoprotein lipase LPL (oligodendrocytes) and apolipoprotein APOC1 (microglia) were concordantly elevated, suggesting modifications in lipid transport and metabolism (Loving et al. 2021; Fuior and Gafencu 2019).

#### v) Cytoskeletal and Extracellular Matrix (ECM) Remodeling

In PD, actin-associated proteins ACTB, and DSTN were concordantly downregulated across glial populations and biofluids, whereas ECM-remodeling enzymes MMP2, PLOD1, and centrosomal protein CROCC were concordantly upregulated. In MSA, ECM-associated AEBP1 was concordantly elevated in astrocytes and biofluids. Proteoglycan PRG4 was concordantly upregulated in oligodendrocytes across both PD and MSA. Together, these alterations suggest changes in cytoskeletal organization and ECM remodeling, potentially affecting glial structural dynamics and tissue homeostasis (Bonneh-Barkay and Wiley 2009; Chapman and Sorg 2024).

There were 13 genes (20 overlaps) that exhibited reproducible inverse shifts between the CNS transcriptome and peripheral proteome (**Supplementary Table 3**). These genes included heat-shock proteins (HSP90AA1, HSPA6), the protease HTRA1, synaptic signaling proteins (CAMK2A, GNAI1), BBB glucose transporter SLC2A1, hemostatic factors (VWF, CPB2, F12), and cytoskeletal or membrane-associated proteins (SPTB, TMEM132C, MSN). NRP1 exhibited cell-type-dependent directional relationships, showing concordant upregulation in DA neurons but inverse regulation in astrocytes. These markers represent a number of biological functions implicated in neurodegeneration, including proteostasis, synaptic dysfunction, and neurovascular alterations (Hu et al. 2022; S. Chen et al. 2024; Calabresi et al. 2023; Pervaiz et al. 2022; Pluvinage and Wyss-Coray 2020; Cairns et al. 2004).

### Shared brain–biofluid protein interaction networks converge on core proteostatic, mitochondrial, and vesicular trafficking pathways in PD and MSA

To capture broader shared pathways, we constructed disease-specific STRING PPI networks (Szklarczyk et al. 2025) using DEPs (J.-S. Kim et al. 2026) differentially expressed in ≥ 1 snRNA-seq and ≥ 1 proteomics dataset, excluding age-dependent proteins. In the PD network (**Figure 2B**), SAFE (Baryshnikova 2016) resolved 11 functional clusters encompassing PD-related processes such as protein folding, proteostasis, mitochondria, RNA splicing, antigen processing, lipoprotein/cholesterol metabolism, ECM organization, actin cytoskeleton, and GPCR signaling alongside EV-related pathways including ER–Golgi vesicular transport and SNARE-mediated vesicle fusion (Kouli et al. 2018; Bruno et al. 2026; Hobson and Sulzer 2022; Watson and Stephens 2005; Nakano et al. 2017; Bonneh-Barkay and Wiley 2009; Chapman and Sorg 2024; Loving et al. 2021).

Extracting the PD proteostasis and protein-folding clusters yielded a 74-node subnetwork (**Figure 2C**) comprising four major functional groups: (1) heat-shock chaperones (HSPA1A, HSPA1L, HSPA2, HSPA4L, HSPA6, HSPA8, HSPA9, HSP90AA1, HSP90AB1, HSP90B1, HSPE1, HSPB1, CRYAB) and associated co-chaperones (DNAJA2, DNAJB1, DNAJB2, DNAJB4, DNAJB6, DNAJB9, BAG1, GRPEL1, FKBP4) (Hu et al. 2022), including recurrent cross-omic markers HSP90AA1 and HSP90B1; (2) TRiC/CCT chaperonins (TCP1, CCT2–CCT8), prefoldins (PFDN1, PFDN2, PFDN4, VBP1), and cytoskeletal proteins (TUBA/TUBB isoforms, EEF1A1) (Gestaut et al. 2019); (3) proteasome components (PSMA1/4/7, PSMB1/2/5/6/8/9, PSMD4, PSME4, PSMG2, ADRM1) and ubiquitin-related factors (STUB1, SKP1, FBXO7) (Zheng et al. 2016); and (4) ER protein quality-control and stress-response proteins (CANX, CALR, PDIA3, SDF2, SDF2L1, ERN1, BCL2L1, PRDX1) (X. Chen et al. 2023). Additional peripheral nodes included proteins involved in phosphoinositide signaling (PIP5K1B, PLCG2) and cytoskeletal regulation and transport (CFL2, DYNC1I1). HSP90AB1, HSPA8, and HSP90AA1 exhibited the highest connectivity, whereas α-synuclein (SNCA) showed relatively high betweenness centrality despite its lower degree, suggesting a potential role in linking proteostasis-associated proteins (Han et al. 2020).

Similarly, the 63-node MSA shared PPI network (**Figure 2D**) identified six highly connected hub proteins (degree>10): HSPA8, HSPA9, CCT4, PDIA3, VCP, and KRAS. Notably, five out of six of these hub proteins were involved in protein folding, chaperone activity, and protein quality control, suggesting proteostasis as a prominent functional feature of the MSA network. The remaining hub, KRAS, was associated with intracellular signal transduction along with other signaling-associated proteins including GNA13, GNB2, and GNB4. Beyond these hubs, the network represented diverse cellular processes such as vesicular trafficking (SNAP23, ARF5, ARF6, SDCBP), cytoskeleton organization (recurrent MSN, FLNA, MARCKS), mitochondrial and cellular metabolism (recurrent SLC2A1, PGK1, ETFB, SLC25A3), ECM remodeling (recurrent AEBP1, FBLN5, LOXL1, PLOD1), and immune-related processes (PTPRC, HLA-C, TBXAS1). These findings indicate that proteostasis-associated proteins occupy highly connected positions within the MSA shared brain-biofluid network, alongside a broader range of cellular processes.

## Discussion & Conclusion

In this study, we integrated cell-type-specific brain snRNA-seq profiles with liquid biopsy proteomic datasets to evaluate how CNS transcriptional alterations in PD and MSA are reflected in peripheral biofluids. Brain snRNA-seq meta-analysis of over one million nuclei revealed cell-type-specific molecular perturbations, including impaired mitochondrial and dopaminergic programs in DA neurons, dysregulated inflammatory and phagocytic programs in microglia, compromised glutamate transport and gap-junction coupling in astrocytes, and suppressed myelination coupled with chaperone induction in oligodendrocytes. Cross-omic integration demonstrated that ∼25% of brain DEGs are also detectable as peripheral DEPs in at least one dataset, prioritizing 32 recurrent cross-omic candidate biomarkers exhibiting concordant or inverse brain-biofluid alterations through multi-cohort filtering. Complementary PPI network analyses further illustrated interconnected pathways involving proteostasis, cellular metabolism, vesicular trafficking, and ECM remodeling. Altogether, these findings provide a framework for linking cell-type-specific brain pathology to accessible peripheral protein signatures in synucleinopathies.

A major finding from our cross-omic integration is that peripheral biofluids capture a meaningful fraction of CNS transcriptional alterations. Among the 32 prioritized recurrent candidates, the 20 concordantly regulated proteins spanned several biological processes, including neuroinflammation and immune regulation, proteostasis and protein repair, neuronal signaling, lipid metabolism, and cytoskeletal and ECM remodeling. Notably, complement proteins C1QB, C3, and C5 were concordantly upregulated across PD brain cell populations and biofluids, consistent with the involvement of innate immune activation and complement-mediated synaptic remodeling in neurodegeneration (Stevens et al. 2007; Castro-Gomez and Heneka 2024). Importantly, these functional categories overlap, as individual proteins often participate in multiple interconnected biological processes. For instance, PRG4, the only cross-omic candidate shared between PD and MSA, is an ECM-associated proteoglycan with reported anti-inflammatory and tissue-protective functions (Bennett et al. 2021). Thus, the biological significance of its concordant upregulation in oligodendrocytes and biofluids across both disorders requires further investigation. Nevertheless, directional concordance neither establishes the cellular origin of circulating proteins nor their direct transport from the CNS, as peripheral responses may also contribute to these signatures.

Conversely, inverse regulation between brain transcripts and circulating proteins revealed an additional dimension of cross-tissue molecular heterogeneity. Broadly, inverse regulations across proteins were involved in protein folding, synaptic signaling, metabolism, hemostasis, and cytoskeleton organization. In particular, HSP90AA1 in PD and HSPA6 in MSA were transcriptionally upregulated across glial lineages yet depleted in corresponding EV and biofluid proteomes. Given their central role in protein folding, aggregate handling, and cellular stress responses, these patterns may reflect differences in intracellular retention, protein turnover, or extracellular release under conditions of proteostatic stress (Höhn et al. 2020; Hu et al. 2022). Pathological sequestration within protein aggregates or impaired vesicular export are plausible mechanisms that remain untested. Accordingly, inverse regulation may reflect distinct central and peripheral regulatory processes involving post-transcriptional regulation, tissue-specific expression, or systemic responses to neurodegeneration, rather than impaired CNS export alone.

Network analyses extended these findings beyond individual recurrent biomarkers. In PD, SAFE analysis identified functionally enriched regions associated with PD pathology and EV biology. Within the 74-node proteostasis-associated subnetwork, heat-shock proteins (HSP90AB1, HSPA8, and HSP90AA1) were highly connected, while SNCA (α-synuclein) exhibited relatively high betweenness, suggesting prominent roles of chaperones and a potential bridging position within this subnetwork. In MSA, five of the six major hubs (HSPA8, HSPA9, CCT4, PDIA3, and VCP) related to chaperone activity or protein quality control, whereas KRAS was linked to PI3K/protein kinase B (Akt) signaling. These observations reinforce the relevance of proteostasis in synucleinopathies (Kouli et al. 2018; Krismer et al. 2024). However, differences in cohort availability and protein coverage limit direct PD-MSA comparisons, and network composition does not establish causal relationships.

An important translational implication is the potential of EV-associated proteomes to complement conventional plasma proteomics, which is constrained by highly abundant circulating proteins (e.g., albumin and immunoglobulins) (Surinova et al. 2011). EVs may offer advantages in biomarker discovery as they cross the BBB, protect their cargo from proteolysis, and preserve multiprotein complexes reflective of their parent CNS cells (Bravo-Miana et al. 2024). Three findings highlight EVs as a critical brain–blood bridge. First, GO Cellular Component enrichment revealed “extracellular exosome” and “extracellular region” among the top enriched categories across all eight liquid biopsy proteomes (**Figure 1B**). Second, many of our top recurrent cross-omic biomarkers, including CHI3L1, ACTB, DSTN, CAMK2A, HSPA6, TMEM132C, and MSN, were identified in EV-fractionated datasets, with CHI3L1 recurring across multiple EV fractions. Third, cross-omic PPI networks (**Figure 2B, D**) converged directly on ER–Golgi vesicular transport, SNARE-mediated membrane fusion (SNAP23), small GTPases (ARF5, ARF6), and exosome biogenesis (SDCBP/Syntenin-1). These observations align with evidence linking impaired proteostasis to vesicular release of misfolded α-synuclein (Xie et al. 2022; Bravo-Miana et al. 2024). However, CNS specificity or diagnostic superiority over conventional profiling are not directly demonstrated, requiring matched EV and non-EV analyses with appropriate assessment of vesicle purity, protein localization, and tissue origin.

Several strengths and limitations warrant consideration. This study integrated 16 independent transcriptomic and proteomic datasets, encompassing over one million brain nuclei and over 600 liquid biopsy samples. Multi-cohort recurrence filtering increased confidence in the reproducibility of prioritized candidates, while excluding previously reported age-dependent proteins from network analyses to reduce potential age-related confounding. Limitations include heterogeneities in sampled brain regions, disease stages, biofluid types, EV isolation procedures, and mass spectrometry platforms. The use of nominal significance thresholds also introduces the possibility of false-positive findings across large-scale molecular comparisons, emphasizing the need for independent validation. Importantly, MSA snRNA-seq data came from only one prefrontal cortex cohort (Nido et al. 2025), preventing assessment of brain DEG recurrence across independent MSA datasets and limiting disease-relevant regions such as the SN. Furthermore, transcriptomic and proteomic datasets were obtained from independent, unmatched cohorts, hindering direct within-individual correlations between brain gene expression and circulating protein abundance. Finally, STRING-derived functional associations and network connectivity do not establish direct physical interactions or disease mechanisms.

Future studies should validate the 32 cross-omic candidates in independent longitudinal cohorts of prodromal and established PD and MSA patients. In particular, immunoaffinity isolation of cell-type-specific EVs from plasma, targeting neuronal (ATP1A3, NCAM1), astrocytic (SLC1A3/GLAST), microglial (TMEM119), or oligodendroglial (MOG, CNP) surface markers, will be crucial to verify the cellular origin of candidate cargoes. Integrating EV proteomics with EV transcriptomics, lipidomics, and α-synuclein seed amplification assays may further improve differential diagnosis between PD and MSA.

In conclusion, EV proteomes capture a selective, biologically informative component of cell-type-specific CNS dysregulation in PD and MSA. The 32 recurrent cross-omic candidates and convergent proteostasis, mitochondrial, and vesicular trafficking pathways establish a quantitative multi-omics foundation for translating EV-based liquid biopsies into clinical neurology.

## Data Availability

The datasets presented in this study are included in the **article/Supplementary material**; further inquiries can be directed to the corresponding author.

## Author Contribution

**EHL:** Data curation, Formal analysis, Investigation, Visualization, Software, Writing – original draft, Writing – review & editing. **YL:** Data curation, Formal analysis, Investigation, Visualization, Software, Writing – original draft, Writing – review & editing. **KBJ, HyS, JH, JHS, GP, MSK:** Software, Writing – review & editing. **HwS, EL, CS:** Visualization, Writing – review & editing. **J-HP, J-HC:** Funding acquisition, Writing – review & editing. **HL, J-YA, K-JY, H-JK:** Supervision, Resources, Writing – review & editing. **J-SK**: Methodology, Software, Supervision, Visualization, Writing – review & editing. **D-KK:** Conceptualization, Supervision, Methodology, Project administration, Resources, Writing – original draft, Writing – review & editing, Funding acquisition. **J-EK:** Supervision, Funding acquisition, Writing – review & editing.

## Generative AI Statement

The author(s) declared that Generative AI was used in the creation of this manuscript. During the preparation of this manuscript, the authors used ChatGPT (OpenAI) and Gemini (Google) only to improve manuscript clarity and readability. The authors used FigureLabsAI to generate the initial draft of **Figure 1A**, but this figure panel was extensively revised afterward. The authors have reviewed and edited all AI-assisted content and take full responsibility for the final version of the manuscript.

## Supplementary Materials

### Supplementary Methods

#### Collection of liquid biopsy proteomics datasets

We collected eight liquid biopsy proteomics datasets from the ProteomeXchange Consortium of Proteomics Resources (Deutsch et al. 2023), including one dataset generated in our previous longitudinal Parkinson’s disease study (PXD061098) (J.-S. Kim et al. 2026) (**Supplementary Table 1**).

#### Quantification and processing of liquid biopsy DDA proteomics datasets

Data-dependent acquisition (DDA) proteomics datasets were quantified using MaxQuant (version 2.6.8.0) (Cox and Mann 2008). The protease digestion parameter was set according to the enzyme used in the original study for each dataset. Peptide and protein identification was performed against the UniProt human reference proteome (March 2026) with a false discovery rate (FDR) of 5%, while all other parameters were kept at their default settings. Contaminants, decoys, and proteins identified only by site were removed from the MaxQuant outputs. For label-free datasets, label-free quantification (LFQ) intensities generated by MaxQuant were used for downstream analysis. The tandem mass tag (TMT)-based DDA dataset was normalized using the internal standard.

#### Quantification and processing of liquid biopsy DIA proteomics datasets

Data-independent acquisition (DIA) proteomics datasets were quantified using the academic version of DIA-NN (version 2.3.2) (Demichev et al. 2020). For each dataset, an *in silico* spectral library was generated from the UniProt human reference proteome (March 2026) using the protease specified in the corresponding publication. The FDR threshold was set to 5%, and all other parameters were retained at their default values. Label-free DIA datasets were subsequently quantile-normalized, and missing values were imputed using half of the minimum observed intensity.

Differential protein expression analysis was performed separately for each dataset on log_2_-transformed, normalized protein abundances using empirical testing (J.-S. Kim et al. 2026; Jo et al. 2025).

#### GO CC enrichment analysis of proteomics datasets

Gene Ontology (GO) Cellular Component (CC) enrichment analysis was performed across all eight datasets using DAVID (D. W. Huang et al. 2009) to evaluate the representation of extracellular vesicle (EV)-associated cargo. For seven datasets (ranging from 248 to 2,502 post-QC proteins), all detected proteins were used as the query list. For the deep DIA plasma dataset PXD061098, which detected 6,505 proteins, the top 2,000 most abundant proteins were analyzed to comply with DAVID’s input size limit (<3,000 identifiers), prevent statistical dilution of fold-enrichment scores caused by an oversized query list, and match the proteome coverage depth of the other cohorts for cross-dataset comparison.

#### Collection of brain snRNA-seq datasets

We collected eight brain snRNA-seq datasets from public and controlled-access data repositories (**Supplementary Table 2**). For sn01-08, we obtained the processed expression count matrices and associated metadata provided by the original authors and utilized them directly for downstream analysis.

#### Quality control of snRNA-seq data

Quality control (QC) was performed uniformly across all eight datasets in R using Seurat (v5) (Hao et al. 2024), with cell quality metrics calculated based on Ensembl gene annotations (v108, GRCh38). Doublets identified on a per-sample basis using scDblFinder (v1.24.10, default parameters) (Germain et al. 2021) were discarded, as well as cells with log_10_(UMI counts) or log_10_(detected genes) deviating by more than 3 median absolute deviations (MADs) from the sample median, or with >5% mitochondrial genes or ribosomal protein gene counts. For sn03, samples containing fewer than 300 cells were excluded following initial QC, and only patients with both NR4A2-positive and NR4A2-negative fractions remaining were retained to ensure representation of cell types from both fractions within each patient. Gene filtering excluded genes detected in ≤ 3 cells, mitochondrial genes, ribosomal protein genes, long non-coding RNAs such as MALAT1, and non-Ensembl gene identifiers.

#### Processing and annotation of snRNA-seq clusters

Downstream analyses were performed on an integrated brain dataset generated by merging individual datasets in AnnData format and processed using Scanpy (v1.12) (Wolf et al. 2018). Raw RNA counts were normalized, log-transformed, and highly variable genes (HVGs) were selected (3,000 genes for individual datasets and 6,000 genes for the integrated brain dataset) using the Seurat v3 flavor (Stuart et al. 2019), stratified by batch to mitigate selection bias.

To correct for technical batch effects and sample-level variation, deep generative modeling was performed using scVI (scvi-tools v1.4.2) (Lopez et al. 2018; Gayoso et al. 2022). The model was trained on the raw counts of selected HVGs, with sample identifiers set as the batch key. To account for additional confounders, available metadata were incorporated as covariates: categorical variables included sex, brain bank source, Braak stage, and cause of death, and continuous variables included age, RNA integrity number (RIN), and post-mortem interval (PMI). The resulting 30-dimensional latent embeddings were used to construct k-nearest neighbor (k-NN) graphs for Leiden clustering (resolution=0.5, igraph implementation) (Traag et al. 2019) and Uniform Manifold Approximation and Projection (UMAP) visualization (McInnes et al. 2018).

Ensembl gene identifiers were mapped to gene symbols using Ensembl gene annotations (v108, GRCh38) prior to cell type annotation. Initial cell-type annotations were generated using CellTypist (v1.6.3) (Domínguez Conde et al. 2022) with the pretrained Adult_Human_PrefrontalCortex model (Ma et al. 2022) and refined by cluster-level majority voting. Final annotations were manually curated based on majority-voted predictions, significant cluster markers, and canonical lineage markers of major brain cell types. Cluster markers were identified using one-versus-rest, two-sided Wilcoxon rank-sum tests (Wolf et al. 2018), with adjusted P values <0.05 considered significant.

#### Pseudobulk differential gene analysis of snRNA-seq data

Pseudobulk count matrices for each dataset were generated by summing raw gene counts within each cell type per sample using decoupleR (v2.1.6) (Badia-I-Mompel et al. 2022). Cell types were analyzed only when at least two pseudobulk samples were available in each diagnostic group. Within each cell type, genes with ≥10 counts in at least two pseudobulk samples were retained. Differential expression analysis was performed separately for each dataset using PyDESeq2 (v.0.5.4) (Muzellec et al. 2023) by fitting negative binomial generalized linear models with diagnosis as the sole explanatory variable. Differential expressions (PD vs. HC and MSA vs. HC) were assessed using Wald tests, with P values adjusted using the Benjamini–Hochberg procedure (Benjamini and Hochberg 1995).

#### Identification of differentially expressed genes and proteins

Differentially expressed genes (DEGs) and differentially expressed proteins (DEPs) were identified using uniform thresholds of |log_2_FC| > 0.5 and *p* < 0.05 across datasets. Exceptionally, for the snRNA-seq dataset GSE178265 (sn03) (Kamath et al. 2022), targeted fluorescence-activated nuclei sorting (NR4A2-positive enrichment) during sample preparation captured a disproportionately large number of nigral neurons compared to unsorted brain cohorts, resulting in substantially higher pseudobulk statistical power and an inflated number of neuronal DEGs at the baseline threshold. To account for this protocol-driven sensitivity difference and prevent this single cohort from dominating downstream multi-dataset recurrence filtering (n ≥ 2), we applied a more stringent effect-size threshold of |log_2_FC| > 1.0 and *p* < 0.05 to neuronal populations in GSE178265. Subsequent cross-omics analyses focused on DEGs from four major CNS cell types: dopaminergic (DA) neurons, astrocytes, oligodendrocytes, and microglia.

#### Mapping between gene and protein identifiers

To enable cross-omics integration, Ensembl gene identifiers from the snRNA-seq datasets and UniProt accession numbers from the proteomics datasets were standardized to official HUGO Gene Nomenclature Committee (HGNC) gene symbols using Ensembl annotations (v108, GRCh38) and the UniProt human reference proteome (March 2026), respectively. For protein groups containing multiple UniProt accessions, the gene symbol corresponding to the leading protein was assigned, and any entries lacking a valid gene symbol mapping were excluded from downstream integrative analyses.

#### Cross-omics integration of brain transcriptomics and liquid biopsy proteomics

To systematically evaluate how cell-type-specific brain transcriptional changes translate into circulating proteomic signatures, we performed a two-step cross-omics integration across PD and MSA (**Fig. 2A**). First, we assessed baseline cross-tissue representation by intersecting protein-coding brain DEGs with liquid biopsy DEPs altered in at least one dataset per modality. Second, to prioritize robust and reproducible biomarkers, we defined recurrent DEGs and recurrent DEPs as features significantly altered in the same direction across at least two independent datasets (n ≥ 2) within each modality. For PD, recurrent cell-type-specific brain DEGs (≥ 2 of 8 PD snRNA-seq datasets) were intersected with recurrent PD liquid biopsy DEPs (≥ 2 of 7 PD proteomics datasets). For MSA, because only a single prefrontal cortex snRNA-seq dataset (sn08) was available, all significant MSA brain DEGs were retained and intersected with recurrent MSA liquid biopsy DEPs (≥ 2 of 4 MSA proteomics datasets). Integrative analyses were stratified by disease, cell type, and intra-modality direction of regulation across dopaminergic (DA) neurons, astrocytes, microglia, and oligodendrocytes in PD, and across astrocytes, microglia, and oligodendrocytes in MSA (as nigral DA neurons were not captured in the prefrontal cortex MSA dataset). Finally, the prioritized recurrent cross-omics candidates were classified based on their inter-modality directional relationship into concordantly regulated markers (consistent upregulation or downregulation in both brain and biofluids) and inversely regulated markers (opposite directional shifts between the CNS transcriptome and peripheral proteome).

#### Network analysis of recurrent markers in PD

For network analysis, we expanded the inclusion criteria to markers differentially expressed in ≥1 snRNA-seq dataset and differentially abundant in ≥1 proteomics dataset. Genes were pooled across cell types, and age-dependent proteomes were excluded. Disease-specific protein–protein interaction (PPI) networks were constructed using STRING v2.2.0 (Doncheva et al. 2019) in Cytoscape (Shannon et al. 2003) (version 3.10.4), with a minimum interaction confidence score of 0.7. Spatial Analysis of Functional Enrichment (SAFE; version 1.0.0.beta7) (Baryshnikova 2016) was then applied to identify network regions enriched for Gene Ontology (GO) terms.

#### Network analysis of recurrent markers in MSA

For MSA, the same inclusion criteria as those used to identify recurrent markers were applied. A PPI network was constructed using STRING, with nodes shaped according to degree (diamond for >10 edges) and colored according to dataset recurrence (dark blue for proteins detected as differentially abundant in ≥2 proteomics datasets).

### Supplementary Tables

**Supplementary Table 1.** List of collected liquid Biopsy EV proteomics datasets

**Supplementary Table 2.** List of collected post-mortem brain snRNA-seq datasets

**Supplementary Table 3.** List of recurrent markers identified from cross-omics integration

